# epiDELO resolves inter- and intra-cellular DNA methylation heterogeneity from nanopore long reads

**DOI:** 10.64898/2026.12.21.775794

**Authors:** Johanna Denkena, Leone Albinati, Johannes Hellmuth, Alexander Graf, Andrea Rivero, Roser Zaurin Quer, Stefan Krebs, Heinrich Leonhardt, Oliver Weigert, Renée Beekman, Maria Colomé-Tatché

## Abstract

DNA methylation heterogeneity can reflect differences between cell populations, epigenetic states and alleles, but population-averaged measurements cannot resolve how these patterns are organized along individual DNA molecules. Here, we present epiDELO, a computational pipeline for deconvoluting DNA methylation signatures from Oxford Nanopore long-read sequencing data. epiDELO groups reads according to shared methylation patterns without requiring a predefined number or biological origin of the resulting clusters. In an in silico mixture of three breast cell lines, epiDELO recovered both cell-line-specific methylation signatures and shared intra-cellular methylation states, with cluster assignments remaining robust upon subsampling, although reliable resolution of increasingly complex methylation mixtures depends on sufficient coverage per cluster. Applied to a leukemic mantle cell lymphoma sample, epiDELO identified heterogeneous regions enriched for polycomb-associated chromatin states and carrying methylation patterns consistent with proliferation-associated epigenetic drift. Integration with haplotype information further revealed allele-specific methylation, including known imprinted regions and putative clonally propagated methylation states. These results establish epiDELO as a flexible framework for resolving inter- and intra-cellular DNA methylation heterogeneity at single-molecule resolution.

## Introduction

DNA methylation (DNAm) is a robust, yet dynamic epigenetic modification associated with the regulation of gene expression, cellular identity and development (32; 51). DNAm patterns differ substantially between cell types and cellular states and can provide information about their developmental history (32). Similarly, DNAm can vary within cellular populations as a consequence of differentiation, ageing and stochastic epigenetic changes, as well as disease-associated processes (51; 47). Additional heterogeneity can arise between homologous alleles, including allele-specific DNAm associated with genomic imprinting or local genetic variation (44). Consequently, a biological sample can contain multiple distinct DNAm patterns originating from both intercellular and intracellular sources.

Heterogeneity is particularly frequent in cancer, which is often characterized by both genetic and epigenetic alterations (6; 35). Many tumours are characterized by common, yet stochastic epigenetic features, such as hypermethylation in CpG-rich regions and loss of DNAm in partially methylated domains. In addition, individual cancer subtypes exhibit distinct DNAm signatures, partly reflecting the cell-of-origins epigenetic landscape (51; 18). At the molecular level, cancer cells are frequently characterised by locally disordered DNAm patterns, which, despite their apparent stochasticity, can remain remarkably stable over prolonged periods of disease progression (51). The potential of these signatures for tumour classification has recently been demonstrated in hematolymphoid neoplasms, where DNAm profiling identified distinct DNAm classes corresponding to established disease entities and clinically relevant subgroups (46). Furthermore, large-scale epigenetic effects can also arise from genetic mutations that affect genes encoding epigenetic regulators (35). Somatic genetic mutations as well as epimutations (changes in DNAm) have been used to construct overlapping phylogenies in glioblastoma and prostrate cancer, suggesting coevolution of genetic alterations and aberrant DNAm (5; 34; 35). On the other hand, in acute myeloid leukaemia, epigenetic and genetic changes have been shown to follow independent kinetics (28). Thus, DNAm heterogeneity can provide information that is complementary to genetic variation when characterizing heterogeneous cellular populations.

Most profiling approaches measure DNAm as an aggregate across many DNA molecules. The resulting DNAm level at an individual CpG represents the proportion of molecules carrying a methylated cytosine but does not retain information about the combined behaviour of methylated CpGs on individual DNA molecules. Consequently, identical methylation levels averaged over neighbouring CpGs can arise from very different underlying DNAm patterns (56; 33). For example, intermediate DNAm may reflect a relatively homogeneous population of partially methylated molecules or a mixture of highly methylated and unmethylated molecular populations (51). Distinguishing these possibilities is important for identifying DNAm signatures associated with different cell populations, epigenetic states or alleles (56; 33; 51).

Multiple published methods use DNAm to infer subclonal populations and estimate complex cellular compositions based on marker loci with distinct DNAm profiles (27; 25; 52; 8; 48). Specifically in cancer, deconvolution is commonly used to estimate tumour purity and characterize the tumour microenvironment, including lymphocyte infiltration, which is generally associated with a favourable prognosis (8). It can also be used to assess intra-tumour heterogeneity, which may provide insights into tumour aggressiveness (25). However, these methods need a set of predefined or inferred marker loci with different DNAm between the subpopulations, which requires prior knowledge of the populations to deconvolute. Moreover, these approaches have been predominantly developed for microarray technologies and short-read bisulfite sequencing. While such data provide accurate estimates of methylation levels at individual CpGs and can support cellular deconvolution, their ability to reconstruct DNAm patterns along individual DNA molecules is constrained by the genomic span of the reads (3; 56). Single-cell DNAm sequencing provides a complementary solution by directly separating DNAm profiles between cells, but these approaches remain comparatively sparse, technically demanding and costly when large numbers of cells or extensive genomic coverage are required (48; 19).

Long-read sequencing provides an alternative means to resolve DNAm heterogeneity at the single-molecule level. Oxford Nanopore Technology (ONT) sequencing is capable of simultaneously measuring DNA sequence and its chemical modifications, such as cytosine methylation, without prior bisulfite conversion (22). Moreover, nanopore sequencing generates reads spanning tens of kilobases, and ultra-long sequencing protocols even reach hundreds of kilobases, which enables the observation of multiple CpGs on the same DNA molecule (29). This makes it possible to analyse extended DNAm patterns rather than individual CpGs or short epi-alleles and to relate these patterns to genetic variation present on the same molecule. A growing number of computational methods exploit these properties to study specific aspects of DNAm heterogeneity. NanoMethPhase uses genetic variants to construct haplotype-resolved nanopore methylomes (1), while MethPhaser uses DNAm patterns to extend genetically defined haplotype blocks (13). Other approaches address DNAm heterogeneity more directly. asms has used methylation-based segregation of reads to identify candidate allele-specific DNAm without requiring prior genetic phasing (43), while PoreMeth2 quantifies changes in the diversity and frequency of epi-alleles between samples (33). Together, these developments demonstrate the increasing potential of long-read sequencing for resolving DNAm states that are obscured by population-average measurements. However, existing approaches generally address particular forms of heterogeneity, such as local epi-allele diversity or allele-specific DNAm, rather than treating the reconstruction of distinct methylation-defined molecular populations as a general unsupervised deconvolution problem.

An additional challenge is that heterogeneous DNAm patterns within the same sample can originate from multiple, potentially overlapping biological processes (51). CpGs informative of cell identity, differentiation history, disease-associated alterations or allele-specific DNAm may all contribute to the separation of molecular populations. Thus, the number of distinct DNAm states present in a sample is not necessarily known in advance, particularly when heterogeneity arises between cellular populations rather than alleles. Moreover, not all sources of DNAm variation are relevant to a given biological question. A general framework for methylation deconvolution should therefore ideally not make any assumptions about the number of molecular populations to be reconstructed and allow DNAm features to be queried according to the observed data as well as the biological context or question.

To address this need, we present epiDELO (epigenetic DEconvolution of LOng-read data), a nextflow pipeline for the deconvolution of DNAm signatures from nanopore long-read sequencing data. We adapt the ploidy-agnostic clustering strategy implemented in nPhase (45), originally developed for long-read haplotype phasing, to group reads according to shared DNAm patterns. By combining information across overlapping reads, the method enables the reconstruction of distinct DNAm signatures across large genomic regions. The flexible pipeline also separates the selection of DNAm features from the reconstruction of molecular populations. This allows either the number of methylation-defined populations to emerge from the structure of the DNAm data or the feature space to be tailored to the biological source of heterogeneity under investigation. Importantly, the method does not require the observed heterogeneity to be attributed *a priori* to a particular biological source. Distinct DNAm signatures may therefore reflect differences between cells or cellular populations, as well as intra-cellular differences.

We demonstrate the capabilities of molecular DNAm deconvolution using an in silico mixture of breast-derived cell lines, including its robustness to subsampling. We further apply the approach to a non-nodal mantle cell lymphoma (nnMCL) sample and recover DNAm heterogeneity consistent with known epigenetic alterations in B-cell malignancies. Finally, we show that methylation-based deconvolution can recover allele-specific DNAm, demonstrating that the same framework can resolve DNAm heterogeneity arising from differences between homologous alleles. Together, these analyses establish long-read DNAm deconvolution as a general approach for resolving biologically distinct DNAm signatures within heterogeneous samples.

## MATERIALS AND METHODS

### epiDELO identifies and deconvolutes heterogeneous DNA methylation patterns from long-read sequencing data

The epigenetic DEconvolution of LOng-read data (epiDELO) pipeline enables the identification of inter- and intra-cellular DNAm signatures by deconvoluting epigenetic heterogeneity present in bulk long-read sequencing data. The workflow consists of two main steps: first, the identification of genomic regions containing informative DNAm variation and, second, the deconvolution of single-molecule DNAm patterns within these regions (Figure 1).

**Figure 1.**
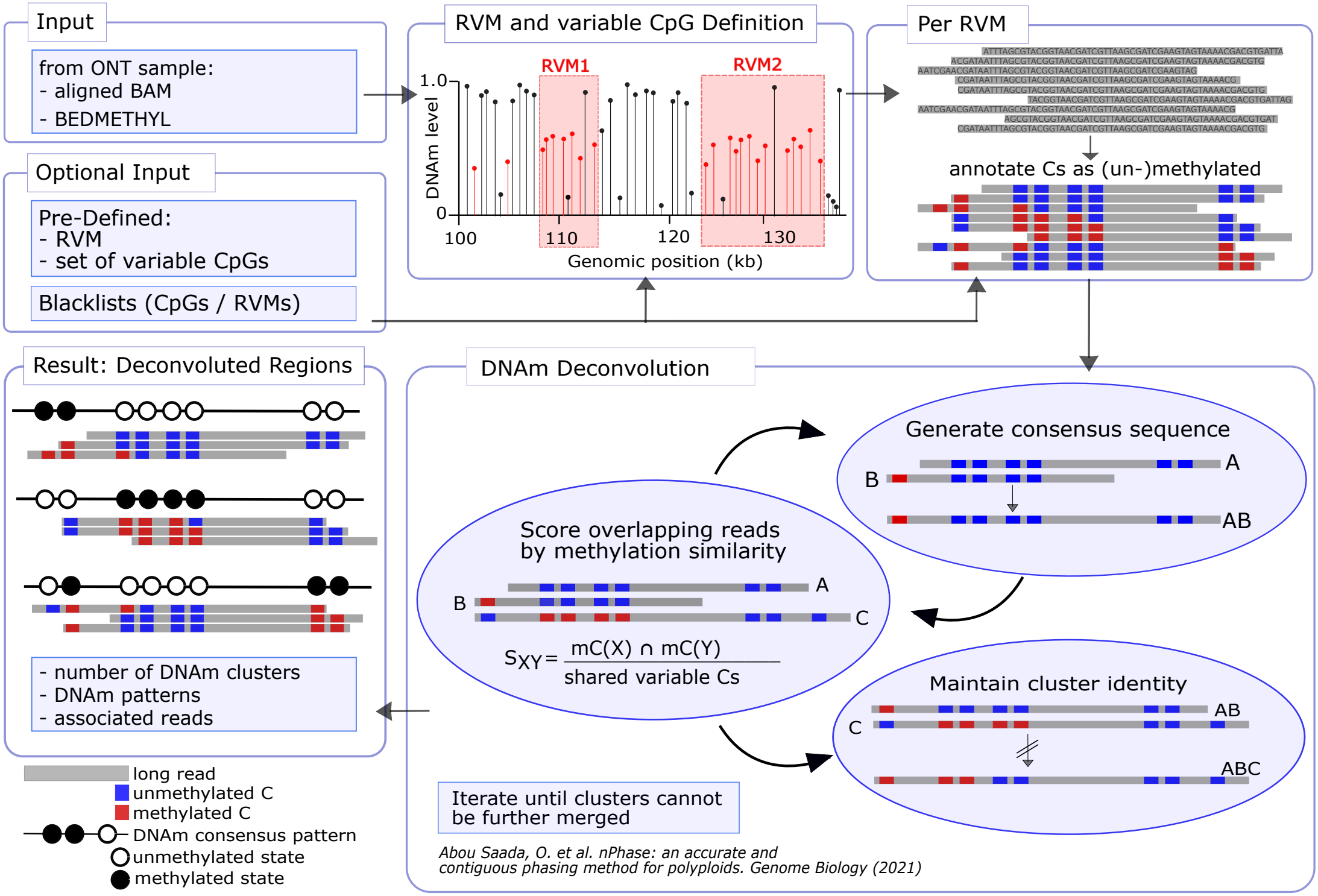
epiDELO pipeline: The obligatory input includes an aligned and sorted bam file of long-read ONT sequencing as well as bulk DNAm pileup in bedmethyl formal, such as produced by modkit (40). Optional input include pre-defined RVMs and positions of variable CpGs that can be used for DNAm deconcolution, furthermore blacklists of CpG or RVM positions can be provided. If no RVMs or CpG positions are provided, the RVMs - regions with high density of variable CpGs - and sets of variable CpGs will be calculated from the bulk bedmethyl file. If RVMs and CpG positions are supplied, this is skipped, however, if only one of the two are supplied, RVMs will either be defined based on supplied CpG positions or variable CpGs positions will be identified inside supplied RVMs. Blacklisted CpGs or regions will be either removed from pre-defined RVMs/positions or removed during *de novo* definition of RVMs. For each RVM, long reads are extracted and A, G and T nucleotides are masked, while methylated Cs are annotated as T. Only variable CpG sites are used for clustering. The nPhase phasing algorithm iteratively scores reads and/or consensus sequences by similarity and clusters the most similar, until the remaining clusters reach a threshold of maximum dissimilarity. The results are the number of DNAm clusters and respective consensus DNAm patterns, als well as the reads assigned to each DNAm cluster.

epiDELO first identifies CpG positions that show sufficient variability to contribute to the separation of different DNAm patterns. Variable CpGs are selected based on minimum sequencing coverage and a user-defined range of intermediate (bulk) methylation levels. Unless otherwise stated, in this study we required a minimum coverage of 10 reads and a DNAm level between 0.25 and 0.75. CpGs outside this range are not used for deconvolution because positions that are consistently methylated or unmethylated provide little information for distinguishing heterogeneous molecular populations.

Since CpGs are not uniformly distributed across the mammalian genome, epiDELO does not apply deconvolution indiscriminately to all aligned reads. Instead, it identifies regions with a high density of variable CpGs, hereafter referred to as regions of variable methylation (RVMs). These RVMs are constructed using a 1-kb sliding window and computing the density of variable CpGs inside each window. By default, windows with a variable-CpG density above the 99.9th percentile of all windows are retained. Adjacent or overlapping windows as well as windows separated by less than the maximum read length of the respective dataset are collapsed into larger RVMs. These RVMs therefore represent genomic intervals in which the density of informative CpGs is sufficiently high to support long-read DNAm deconvolution.

The definition of the genomic feature space can also be adapted to the biological question. Instead of identifying RVMs *de novo*, users may provide predefined genomic regions and/or CpG positions of interest. Sets of CpGs can additionally be excluded from RVM construction and downstream deconvolution using a blacklist. This allows prior biological information to be incorporated into the analysis. For example, when investigating tumour-associated DNAm heterogeneity, CpGs already variable in a matched healthy population or at an earlier differentiation stage can be excluded if the aim is to focus specifically on newly acquired variation. Likewise, CpGs associated with known sources of heterogeneity, such as allele-specific DNAm, can be specifically profiled in a sample of interest.

Once RVMs and the CpG positions used for clustering have been defined, epiDELO extracts the long reads overlapping each region and converts their DNAm information into a sequence representation compatible with haplotype-phasing algorithms. For this purpose, CpG cytosines are represented according to their DNAm state: unmethylated cytosines remain encoded as C, whereas methylated cytosines are converted to T when their modification probability exceeds a defined threshold (default = 0.7). When modification probabilities are available for both 5-methylcytosine (5mC) and 5-hydroxymethylcytosine (5hmC), a CpG is considered modified if either probability exceeds the defined threshold. This transformation converts molecule-specific DNAm states into discrete sequence differences that can be used for read clustering without altering the underlying genomic alignment.

Epigenetic deconvolution is then performed using nPhase, an algorithm originally developed for polyploid haplotype phasing (45). In conventional haplotype phasing, sequencing reads are grouped according to genetic variants that co-occur on the same chromosome (45; 30). epiDELO applies the same principle to DNAm: instead of grouping reads based on their shared genetic variants, reads are grouped according to their DNAm state across pre-defined variable CpGs, thereby reconstructing distinct molecule-level DNAm patterns. Multiple long-read phasing methods are already available, among them WhatsHap, marginPhase, and longPhase for diploid organisms (41; 11; 31) and WhatHap Polyphase, flop, and nPhase for polyploids (49; 50; 45). nPhase is particularly suited for epigenetic deconvolution because, in contrast to other methods, it does not assume a pre-defined ploidy or requires the read coverage to be equally distributed among the resulting haplotypes/clusters. These properties are important when unravelling molecule-level DNAm heterogeneity, where neither the number nor the relative abundance of the underlying molecular or cellular populations is generally known in advance.

Given aligned long reads and variable DNAm positions, nPhase scores every overlapping read pair by similarity (*S* = *N*_shared DNAm states_*/N*_shared variable positions_). The most similar compatible reads are iteratively merged, and a consensus representation of each resulting cluster is used in subsequent rounds of comparison. While the consensus sequence is used for computing similarity between clusters, each read assigned to a cluster is given a vote in the later rounds of clustering. Iteratively, reads and clusters will be scored and merged, unless the merging of two clusters has a significant effect on the cluster identity, which is characterized by all reads assigned to it. This iterative process goes on until all clustering opportunities are exhausted, resulting in a number of clusters, including their respective consensus sequences and read assignment. In this study, nPhase was generally run with a maximum allowed difference for merging two clusters (maxID) of 10%, the parameter for minimal percentage of shared variable positions required for merging (minOvl) set to 10% and a minimum similarity threshold (minSim) of 1%. The output consists of individual DNAm clusters, their consensus patterns and the assignment of individual reads to each cluster, which epiDELO then further summarizes and annotates.

Successful epigenetic deconvolution of each RVM results in one or more DNAm clusters that span one Deconvoluted Region (DR). DRs are generally shorter than RVMs, as they are reduced to the outermost CpG positions within the RVMs. Long RVMs can additionally be separated into multiple DRs when gaps lacking sufficient informative CpGs prevent DNAm clusters from being connected across the complete region. Each DR is characterized by its genomic coordinates, number of deconvoluted DNAm clusters, and the reads assigned to it. Because individual clusters may not span the complete DR, the number of clusters assigned to a DR is defined as the median number of DNAm clusters covering each variable CpG within the region. This provides a representation of the typical number of simultaneously supported DNAm patterns across the DR and avoids inflating cluster counts when discontinuous clusters occur only across a subset of the region (Figure S1).

Together, this workflow allows epiDELO to operate either as a *de novo* discovery approach, in which both variable CpGs and RVMs are identified directly from the sample, or as a biologically informed deconvolution framework in which genomic regions and DNAm features are predefined or selectively excluded.

### Breast Cell Lines

To investigate epiDELOs performance, we obtained nanopore data from 2 breast cancer cell lines (MCF-7 and MDA-MB-231) and one non-tumourigenic breast epithelial cell line (MCF-10A), originally published by Lee et al. (26). Preprocessing, modified basecalling and alignment were done on the raw data using Megalodon v2.4.1 (38), using hg38 as a reference genome. Megalodon provides DNAm information in form of a probability of methylation per C on every read. We called all cytosines with a methylation probability of at least 0.7 as methylated and the rest as unmethylated (38). Lee at al. performed nucleosome footprinting (nanoNOME-seq) on these samples, leaving GpCs in accessible genomic regions methylated. Therefore when investigating CpG DNAm patterns, we excluded all cytosines in GCG context. Each cell line had an approximate 20X coverage. The cell lines were mixed *in silico* before undergoing DNAm deconvolution. DRs were annotated using the Bioconductor annotatr package (7).

In addition to the DRs identified genome-wide, we also specifically looked at regions with known differential DNAm patterns across cell lines previously observed by Lee et al. 2020 (26). For this we supplied epiDELO with bed file of the two regions chr6:169,974,000-169,978,000 and chr19:21,081,000-21,083,500, which identified the relevant variable CpGs before running the DNAm deconvolution.

### Robustness of epiDELO is interrogated by resampling a cell line *in silico* mix

To investigate how the robustness of polyploid phasing for identifying DNAm patterns is affected by read coverage, we applied it to subsamples of the mixed breast cell line data. For this, we used the RVMs on chromosome 6 and extracted all reads overlapping with these regions. Subsets of these reads were sampled at random 1000 times and subsequently deconvoluted in the same way as the full set of reads. This process was repeated four times to make data sets with 90, 80, 70 and 60% of the original reads. This combination of subsampling and bootstrapping allowed us to assess whether the process of deconvolution sorts the same reads into similar DNAm clusters and results in the same number of clusters per DR. For each of the 4,000 epiDELO runs, the adjusted mutual information (AMI) was calculated between the DNAm clusters of the subsampled DRs and the original read assignment of the full data of chromosome 6 (55). Since AMI calculation requires the same set of data points to infer how similar two clustering results are, the original read assignment was reduced to the reads present in the respective subsampling it was being compared to.

### non-nodal Mantle Cell Lymphoma

To test our DNAm-based polyploid phasing pipeline on a primary tumour sample, we utilized whole-genome nanopore sequencing data from a case of non-nodal leukemic mantle cell lymphoma (nnMCL). The experiments were approved by the Clinical Ethics Committee of the Ludwig-Maximilians-Universität in Munich (approval number 223-14) and were in accordance with the Declaration of Helsinki. Peripheral blood mononuclear cells (PBMCs) were isolated from peripheral blood by Ficoll density-gradient centrifugation. Subsequently, nnMCL cells were enriched by magnetic-activated cell sorting (MACS) using CD19 MicroBeads (Miltenyi Biotec, Cat. No. 130-050-301) according to the manufacturer’s instructions. Matched germline genomic DNA was isolated from a buccal swab using the Quick-gDNA MiniPrep Kit (Zymo Research, Cat. No. D3007) according to the manufacturer’s instructions.

Sequencing was done on an Oxford Nanopore PromethION and yielded a mean coverage of 26X. Preprocessing, modified base calling and alignment to hg38 was done on the raw data using Megalodon v2.4.1 (38). epiDELO was used to identify RVMs and deconvolute them on chromosome 1-22, X, Y and M.

Haplotyping of the nnMCL ONT sample was performed via the WhatsHap phase module, using heterozygous variants called from the control WGS sample using freeBayes (41; 16). To asses the agreement between the DNAm clusters and the haplotype phasing, we calculated the Adjusted Rand Index between their read assignments (55). In cases where there were more than 2 DNAm clusters in a DR, the highest ARI was chosen from collapsing every possible combination of DNAm cluster labels into two groups.

To characterize the chromatin state distribution across nnMCL-derived DRs, we calculated the overlap of each DR with the chromatin state annotation in three biological replicates for each of the populations analysed (NBCs, MBCs, and nnMCL). This data was published by Queiros et al. 2016, who had defined the 12 different chromatin states using ChromHMM, segmenting the genome based on combinatorial patterns of 6 histone marks from ChIP-seq experiments (H3K4me1, H3K4me3, H3K27ac, H3K36me3, H3K27me3, and H3K9me3) (12; 42). For each DR and sample, we calculated the fraction of the region overlapping each chromatin state. These fractions were then averaged across replicates within each population and pooled within each cell type to obtain a single overall chromatin state distribution per population. The background was defined as the mean chromatin state distribution across all genomic regions defined in the original study, averaging samples belonging to the same population.

Furthermore,we profiled DNAm levels of variable CpGs across B-cell differentiation. Bulk Whole-Genome Bisulfite Sequencing (WGBS) and HumanMethylation450 BeadChip (Illumina) DNAm data from Queiros et al., 2016, Duran-Ferrer et al., 2020 and Kulis et al., 2015 (42; 10; 21) were retrieved from EGA under accession numbers EGAD00001002434, EGAD00001002330, EGAD00001002291, EGAD00001002361, EGAD00001002416, EGAD 00001002505, EGAD00010000716 and EGAS00001001637. The 450K data comprised around 475,000 CpGs from samples spanning the B-cell differentiation lineage, including 6 hematopoietic stem and progenitor cells (HSPC), 6 pre-B-cells, 5 NBCs from blood, and 10 MBCs, as well as 20 nnMCL samples corrected for purity as described in Queiros et al. 2016 (42). CpG coordinates were converted to hg38 using UCSC’s LiftOver tool from rtracklayer, downloading the appropriate chain file from UCSC (24). The WGBS data included around 29M CpGs from 2 HSPCs 2 pre-B cells, 3 NBCBs, 3 MBCs, and 3 nnMCL samples. Only DNAm levels at variable CpG positions inside nnMCL-derived DRs were considered. Further subsets were created to separately plot CpGs associated with polycomb-associated or heterochromatin regions as well as CpGs inside or outside of known imprinted genes (44).

### Naive B Cells

Naive B cells where extracted from a sample of peripheral blood obtained from a healthy blood bank donor. The experiment was approved by the Clinical Research Ethics Committee of the Parc de Salut Mar in Barcelona (approval number 2026/12801/I) and were in accordance with the Declaration of Helsinki. Six million naive B cells (CD19+/CD27-) from B-cell populations were extracted from a healthy donor. Then we proceeded with the SQL-ULK114 protocol (ONT): we extracted high molecular weight (HMW) gDNA from the cells, skipped the protein separation step to avoid a high loss of DNA and then proceeded with the tagmentation step in which the HMW gDNA was cleaved by a modified transposase that when it cuts adds a specific adapter. Once the DNA was cleaved we added the nanopore-specific adapters and finally, libraries were precipitated and eluted. To check that the size of the libraries was optimal, a TapeStation QC was performed. The sample was sequenced on a Promethion Chip over 7 runs on 2 flow cells. Basecalling was done using the dorado version 1.1.1 with the high accuracy model 5.2.0, reads where aligned to reference genome hg38 with the dorado aligner, which utilizes minimap2 (39). This yielded a mean sequencing coverage of 19X. epiDELO was run with default parameters, however instead of identifying novel RVMs of interest, we deconvoluted the methylome using the same regions identified in the nnMCL sample. For haplotyping, heterozygous variants were identified using clair3 version 1.1.2 and normalized using bcftools *norm* version 1.24 (57; 9), then haplotype phasing was performed using LongPhase version 2.0 (30).

## RESULTS and DISCUSSION

### epiDELO successfully deconvolutes *in silico* mixed breast-derived cell lines

To test the concept of epigenetic deconvolution, we applied it to an *in silico* mix of breast-derived cell lines (MDA-MD-231, MCF-7, and MCF-10A). We identified 2,332 RVMs genome-wide, which covered 37,268,343 bp representing 1.2% of the human genome (hg38). The median RVM size was 1,764 bp, with a minimum size of 1,000 bp (the lower bound of the sliding window), and a maximum size of 651,974 bp. After epigenetic deconvolution of these RVMs, epiDELO identified 2,176 DRs from 2,166 RVM (upon deconvolution some longer RVMs were assigned to multiple non-overlapping DRs). In terms of size, the DRs were slightly shorter than the RVMs (minimum size = 647 bp, median size= 1,523 bp, maximum size = 651,734 bp, Figure 2A).

**Figure 2.**
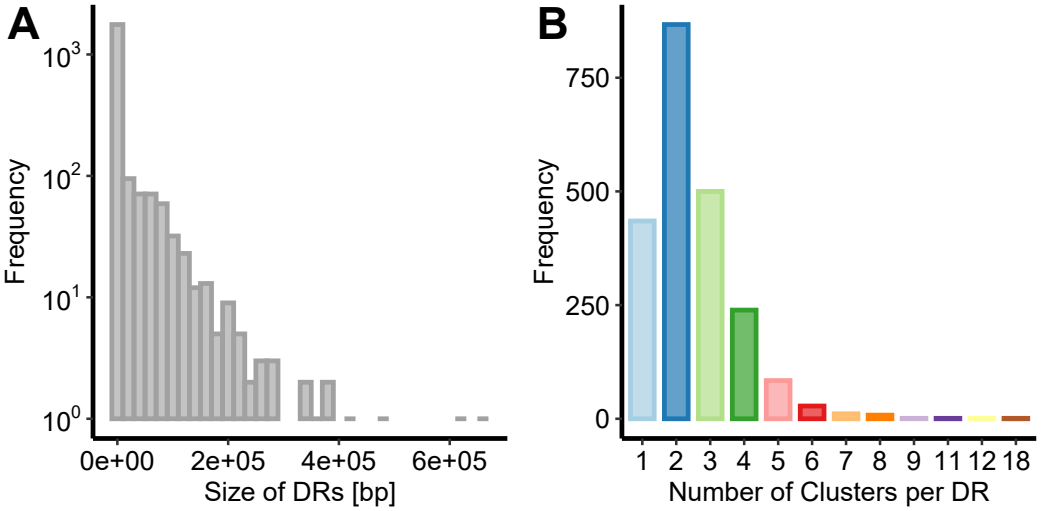
Deconvoluted Regions of breast-derived cell line in silico mix. **(A)** Size distribution of Deconvoluted Regions (DRs), y-axis is log10-scaled. **(B)** Frequencies of the number of DNAm clusters per deconvoluted region.

The majority of DRs (73.8%) were separated into 2, 3 or 4 DNAm clusters, while in 20.0% of the DRs the reads were not separated but assigned to one single cluster. Only 6.1% of deconvoluted regions showed more than 4 clusters (Figure 2B). DRs with a larger number of clusters represent regions of increased epiallelic complexity, in which several distinct DNAm configurations coexist across individual DNA molecules. Biologically, such regions may reflect heterogeneous regulatory states, stochastic DNAm variation, or the coexistence of multiple epigenetic states within and/or between cellular populations (51). Because increasing numbers of clusters reduce the read support available for each individual DNAm configuration, the interpretation of highly complex DRs should nevertheless take local sequencing coverage into account.

Most deconvoluted regions from the breast-derived cell line data with at least two DNAm clusters (n=1,538/1,741) could be assigned to genes and/or promoters, while 209 regions were located in intergenic regions. Among the promoter-overlapping DRs, we observed a 2 clusters spanning the transcriptional start site (TSS) of the SOX11 gene, which is known to be a critical factor in breast cancer growth (53). All but one read from the MCF-10A and MDA-MD-231 cell lines were sorted into one cluster with high levels of DNAm, while the MCF-7 reads fell into another cluster, which showed low DNAm (Figure 3A). These findings are partially reflected by the cancer cell line encyclopedia, showing that DNAm levels 1kb upstream of the TSS of SOX11 are around 0.78 in MDA-MD-231 and 0.03 in MCF-7 (17) (Figure S2). This finding shows that

**Figure 3.**
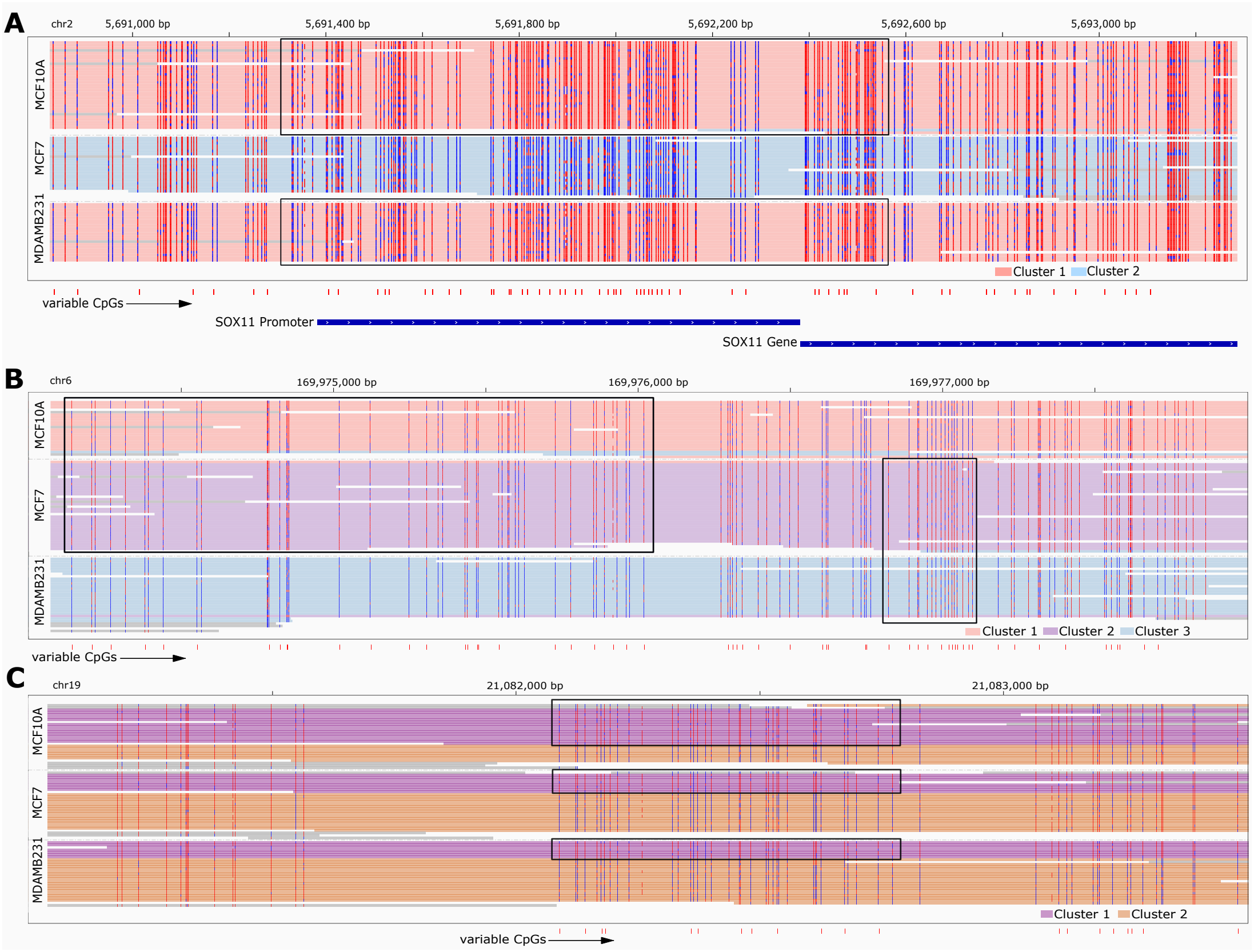
in silico mix of breast-derived cancer cell lines. The colours of the reads correspond to the DNAm clusters they were assigned to. Reads in gray were not assigned to any DNAm cluster. CpG positions annotated as methylated are shown in red, while unmethylated CpGs are shown in blue. **A** Deconvolution of *in silico* mix at SOX11 promoter. Genomic locations of the SOX11 promoter and gene body are shown as blue rectangles. **B** Example region on chromosome 6 showing individual DNAm patterns per cell line. **C** Example region on chromosome 19 showing the same regulatory DNAm pattern in all cell lines.

epiDELO is able to deconvolute cell lines based on their distinct DNAm profiles (comparing MCF-7 versus MCF-10A and MDA-MD-231 at the SOX11 locus) as long as these cells show sufficient DNAm differences (MCF-10A versus MDA-MD-231 at the SOX11 locus).

To further validate how well epiDELO recognizes inter- and intra-sample DNAm patterns, we applied it to two regions with known DNAm patterns to evaluate whether these patterns could be recovered. The first region is located on chromosome 6 and exhibits a unique DNAm pattern for each cell line. More specifically, both MCF-7 and MDA-MB-231 show hypermethylation 1kb downstream of a genomic insertion on chr6:169,976,000, which is absent in MCF-10A. In contrast, both MCF-10A and MCF-7 show high methylation levels at CpGs upstream of chr6:169,976,000 (26). Figure 3B shows the reads in this region, grouped by cell line and coloured by their assigned DNAm cluster. Visual inspection shows a strong agreement between cell line and cluster assignment. Indeed, 92.2% of reads from cluster 1, 95.3% of reads from cluster 2 and 96.3% of reads from cluster 3, originated from the cell lines MCF-10A, MCF-7 and MDA-MB-231, respectively. This result demonstrates that epiDELO deconvolution is able to identify cell-line specific DNAm clusters when the DNAm patterns per cell line are different.

The other region of interest was a heterogeneous region on chromosome 19 (chr19:21,081,000-21,083,500) that covers the TSS of the *ZNF714* gene. This genomic location is characterized by two groups of reads, either predominantly methylated or unmethylated at variable CpG sites in all 3 cells lines. The expression levels of the ZNF714 gene per cell line may be explained based on these DNAm patters: in MCF-7 and MDA-MB-231 more reads were found in the unmethylated state compared to MCF-10A, which is associated with higher expression of ZNF714 in MCF-7 and MDA-MB-231 (26). After applying epiDELO to this region, it was split into only two clusters, one with high DNAm and one with low DNAm. When comparing these two DNAm clusters to the cell lines of origin, we could confirm that epiDELO clustered the reads into two groups based on the two DNAm pattern present in each cell line, rather than recovering the cell lines themselves (Fig. 3C). This is an important distinction to make, as it shows that DNAm deconvolution identifies the DNAm signatures with the strongest differences, whether these are driven by the cell population of origin or by DNAm sub-signatures shared by different cell populations.

### The robustness of epiDELO scales with sequencing coverage

To investigate how robust epiDELO is in the context of decreasing coverage and variation in read composition, subsets of reads were constructed with either 90, 80, 70 or 60% of the total read set from the breast cell line data. Such subsets were drawn randomly 1,000 times per subsampling level and subsequently deconvoluted. To manage computational costs, we used only one chromosome for resampling and chose chromosome 6 since it had a relatively high number of RVMs (138, compared to the average of 98.9). Using 100% of the reads, the number of DNAm clusters per DR varied between 1 and 7, while most DRs were assigned two DNAm clusters (Figure 4A). Variable CpGs inside the profiled DRs were on average covered by 47.5 reads, which did not substantially vary between DRs deconvoluted into different numbers of DNAm clusters. We did however observe a trend of slightly higher coverage in DRs where a larger number of DNAm clusters had been found (Figure 4B).

**Figure 4.**
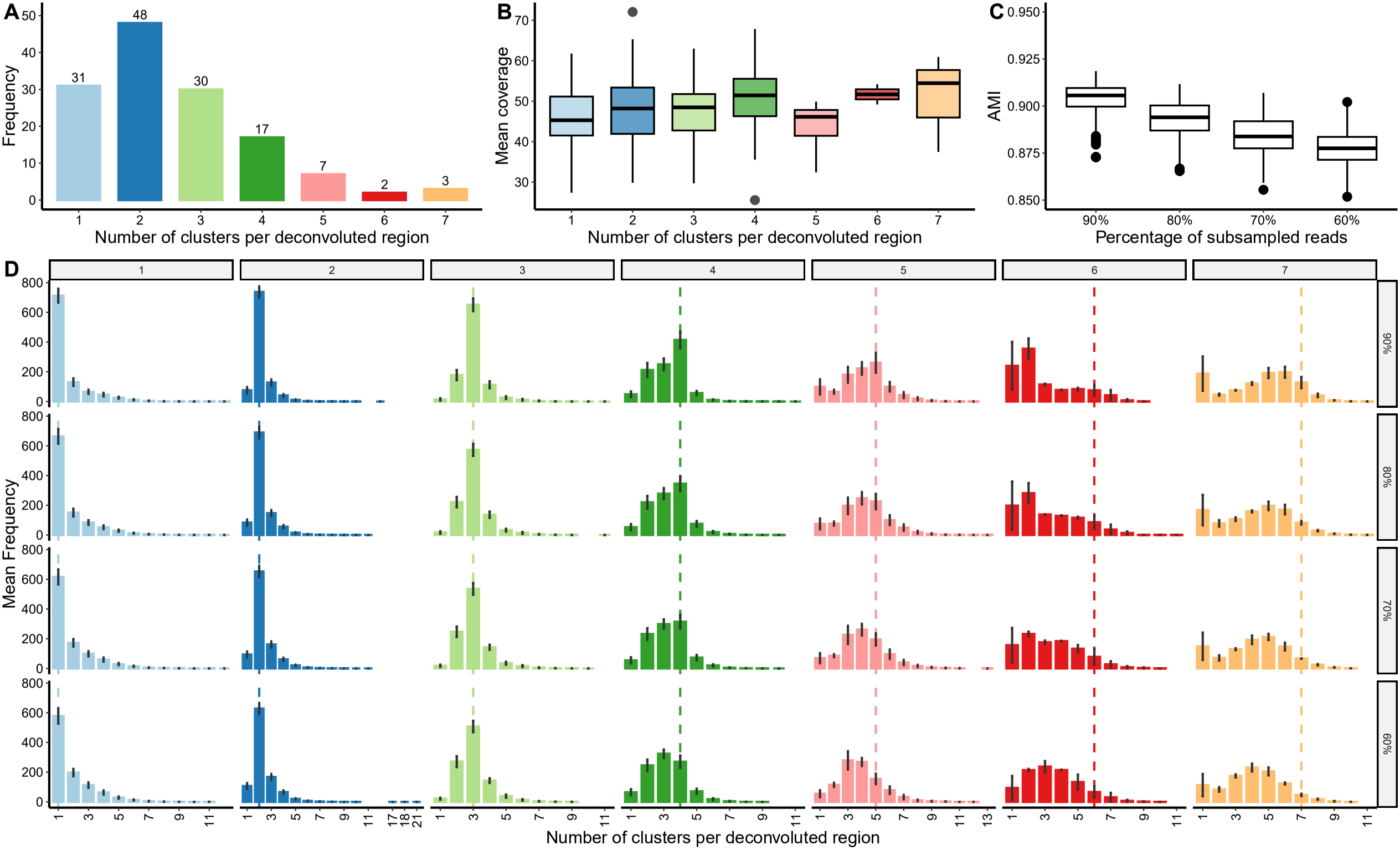
Deconvoluted regions in breast cancer line mix. (**A**) Frequencies of the number of DNAm clusters per DR on chromosome 6 only. (**B**) Mean coverage per DR dependent on number of DNAm clusters per DR (**C**) Adjusted Mutual Information calculated between the deconvoluted total reads of chromosome 6 and the clusters resulting from the 4000 subsampled sets of reads. The AMI values were grouped by the percentage of reads that were sampled (reads were subsampled randomly 1,000 times each at 90, 80, 70 and 60%) (**D**) Frequency of number of clusters per DR after subsampling. The columns of the panel corresponds to the number of clusters per DR that results from the full set of reads on chromosome 6 also shown in **B**. The rows of the panel correspond to the percentage of subsampled reads. The DRs of the subsampled read sets are grouped by which number of DNAm clusters were originally found in the same genomic region and the frequency of how many clusters resulted from deconvolution were averaged over the number of regions in the respective category. The error bars represent the standard error. The dashed line in each column on the panel represents again the original number of clusters per DR for easier orientation.

Per resampling run, the Adjusted Mutual Information (AMI) was calculated between the read-to-cluster assignment of the subsampled read set and that of the total read set (Figure 4C). For resampling at 90% of the total coverage, the AMI values were generally quite high, with a median AMI of 0.90 and a minimal AMI of 0.87. With a decreasing proportion of sampled reads the AMI remained high, with a minimum AMI of 0.85 observed at 60% subsampling of the reads(*≈* median coverage of 28 reads per variable CpG). This suggests that despite a decreasing number of reads and random proportions of each breast cell line, reads are relatively robustly merged into similar DNAm clusters.

Figure 4D shows the effects of lower coverage on the number of DNAm clusters per DR. DRs are categorized by the number of DNAm clusters found at the respective genomic location using the full read set (Figure 4A) as well as by the different subsampling percentages with respect to the total read set. For all DRs in the same category, mean frequencies of number of DNAm clusters per deconvolution were calculated over all resampling runs. For DRs where reads had been originally merged into a single cluster, the highest mean frequency is found at one cluster per region independent of the sampling percentage. Similarly, DRs where originally 2 or 3 clusters were found show a distinct spike at the original number of clusters per region. Furthermore, in category 1, 2 and 3, the results are marginally affected by sampling percentage. Due to the lower coverage per cluster from category 4 onwards, the random selection of reads greatly influences which and how many clusters are recovered as well as how noisy reads can impact the deconvolution in these categories. This can be appreciated from the fact that the majority of resampling runs resulted in fewer clusters per region. Taken together these results indicate that the robustness of epiDELO is dependent on the coverage per DNAm cluster and DRs with a high number of clusters, and less than 10 reads per cluster, should be interpreted with care.

### epiDELO identifies regions affected by proliferation-associated drift in non-nodal mantle cell lymphoma

To exemplify the performance of epiDELO in a more physiological scenario, we applied it to a primary non-nodal mantle cell lymphoma (nnMCL) sample. Analysis of the nnMCL nanopore data yielded 1,699 RVMs, with a median size of 1,960 bp, covering *∼* 0.7% of the human genome. The epigenetic deconvolution resulted in 1,705 DRs, which closely resembled the RVMs in size distribution (Figure S3A).

To first characterize all detected DRs and investigate their potential biological relevance in the context of nnMCL, we overlapped them with histone-mark-based chromatin state data from nnMCL and two healthy B-cell populations, namely naive B cells (NBCs) and memory B cells (MBCs) (54; 4; 12). These populations represent different stages of B-cell differentiation, whereby NBCs are characterized by low levels of proliferative history, while MBCs have undergone antigen-based proliferation. Owing to phenotypic and epigenetic similarity, MBCs have been proposed as the cell type of origin of nnMCL (42; 36). Across the three populations NBCs, MBCs, and nnMCL polycomb-associated chromatin states (H3K27me3 repressed regions and poised promoters) were overrepresented in the detected DRs compared to the genome-wide background (Figure 5A). This likely reflects epiDELO’s preferential detection of CpG-rich regions, which are known targets of polycomb-associated hypermethylation. Heterochromatin was the third most represented state, although reduced relative to the genome-wide background distribution. Together, polycomb-associated and heterochromatin tates accounted for more than 85% of the DRs, whereas functionally active chromatin states only made up a minority. This distribution was not only observed in nnMCL, but also in NBCs and MBCs, suggesting that the association of the detected DRs with inactive chromatin is not tumour-specific.

**Figure 5.**
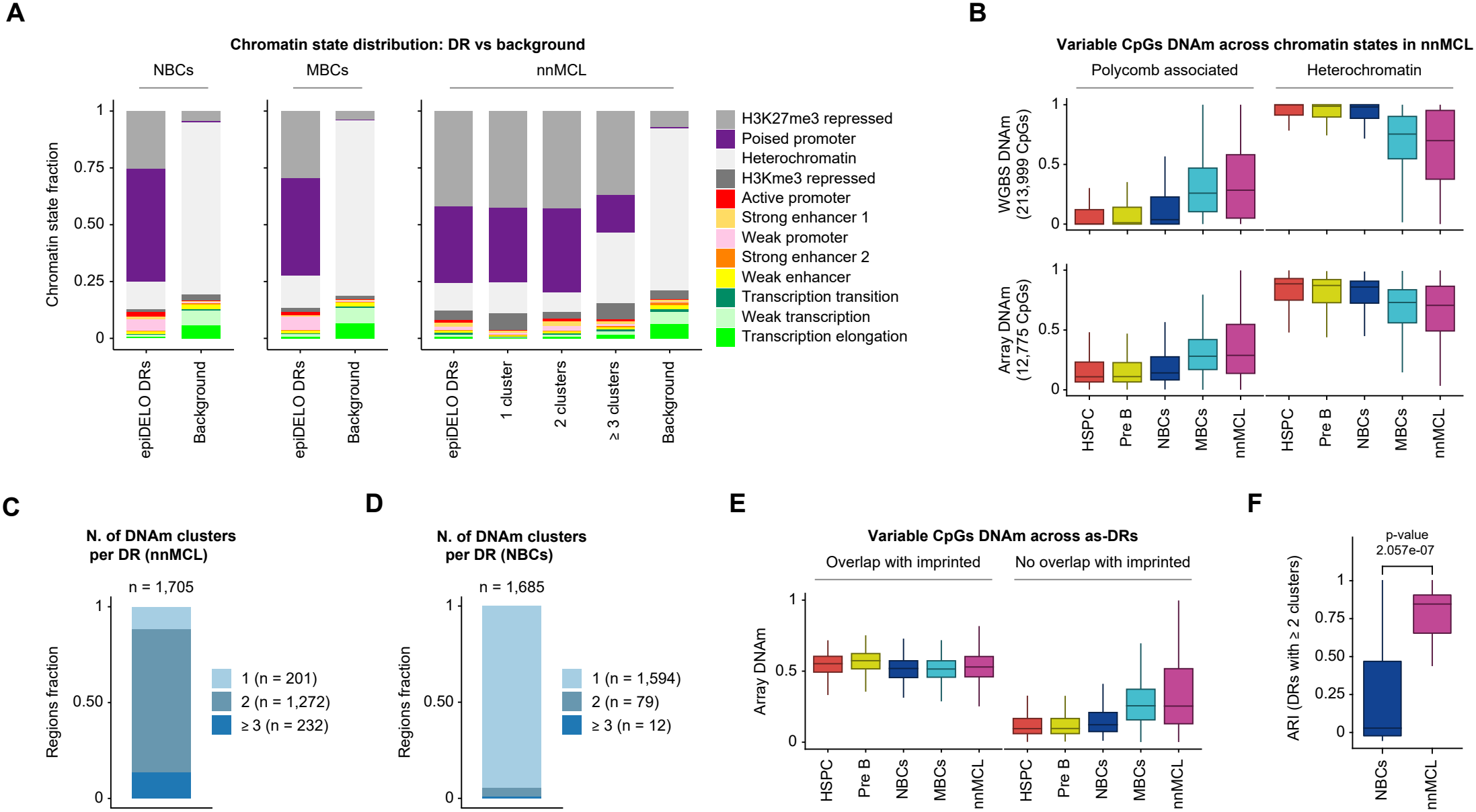
Characterization of epiDELO-defined DRs in nnMCL. (**A**) Chromatin state distribution of the detected DRs and the genome wide background for NBCs, MBCs, and nnMCL. For each region, the fraction assigned to each chromatin state was calculated so that chromatin-state fractions summed to 1. These fraction were then aggregated across all regions and the three samples available for each cell type. (**B**) DNAm levels of the variable CpGs overlapping the detected DRs in the context of polycomb-associated and heterochromatin regions. Both WGBS (top) and array (bottom) are shown. HSPC: hematopoietic stem and progenitor cells; NBC: naive B cells; MBC: memory B cells; nnMCL: leukemic non-nodal mantle cell lymhpoma. (**C**) Number of DNAm clusters per DR calculated for nnMCL sample. (**D**) Number of DNAm clusters per DR calculated for NBC sample on nnMCL-derived RVMs. (**E**) Array-based DNAm levels across B-cell differentiation of variable CpGs located within allele-specific DRs (as-DRs, ARI *>* 0.8), separated according to whether they overlap any of the 72 ubiquitously imprinted differentially methylated regions from Rosenski et al. 2025(44). (**F**) Adjusted Rand Index calculated between read assignment from DNAm deconvolution (epiDELO) and haplotype phasing for DRs with two or more DNAm clusters. The p-value indicates the significance of paired Wilcoxon test between ARI values observed for DRs in NBCs vs. nnMCL.

Both polycomb-repressed and heterochromatin regions are known to be affected by proliferation-associated drift, a stochastic process which reshapes the methylome of highly proliferative cells (10; 2). It is characterized by a gradual gain of DNAm at polycomb-related regions and a loss of DNAm in heterochromatin during the late stages of B cell differentiation. This often occurs mono-allelically within individual cells, without consistent allelic bias. Proliferation-associated drift is considered a major contributor to the remodelling of the DNAm landscape in B-cell malignancies, and has also been associated with prognosis (10; 23). Such processes create a broad heterogeneity in DNAm patterns within tumour samples, which we expect to capture with epiDELO.

To assess whether the detected DRs indeed reflect the known DNAm dynamics of proliferation-associated drift throughout B-cell differentiation, we analysed bulk DNAm datasets from low-proliferative healthy hematopoietic populations (spanning hematopoietic stem cells to NBCs), as well as MBC and nnMCL populations that have undergone B-cell activation associated proliferation (20; 21; 10). Among the nnMCL-derived variable CpGs, those intersecting with polycomb-associated regions showed an increase in DNAm in highly proliferative populations, whereas those located in heterochromatin lost DNAm (Figure 5B). This indicates that most DRs are shaped by proliferation-associated drift. To further confirm these observations, we overlapped the DRs with the epiCMIT signature, a set of 1,348 CpGs which have been previously related to proliferation-associated drift, including CpGs gaining (n=184) and losing (n=1,164) DNAm in relation to proliferation (10). Overall, 107 epiCMIT CpGs overlapped our DRs (7.94% of the epiCMIT signature), 104 of which belonged to the hypermethylating subset. Although hypermethylating CpGs represent a minority in the epiCMIT signature, they account for nearly the entire overlap with the DRs (Figure S3B). This strong bias toward proliferation-associated DNAm gain is consistent with the predominant localization of all detected DRs within polycomb-associated, CpG-rich regions.

Having characterized the epigenetic dynamics within all nnMCL-derived DRs, we next asked how these processes relate to the outcome of DNAm deconvolution. Of 1,705 DRs, 201 DRs were assigned a single DNAm cluster and 1,272 DRs were deconvoluted into 2 clusters, whereas only 232 DRs were separated into 3 or more clusters (Figure 5C and S3C). To investigate whether the number of recovered DNAm clusters was associated with different underlying epigenetic contexts, we again examined the chromatin states intersecting variable CpGs separately for DRs containing one, two, or three or more DNAm clusters (Figure 5A). DRs with one or two clusters were strongly enriched for Polycomb-associated chromatin states, including H3K27me3-repressed regions and poised promoters. In contrast, DRs with *≥*3 clusters contained a substantially larger proportion of CpGs located in heterochromatin (19.4% and 16.4% for DRs with one and two clusters, respectively, compared with 26.4% for DRs with *≥*3 clusters). Together with the DNAm dynamics observed across B-cell differentiation, this suggests that DRs containing one or two clusters are predominantly influenced by Polycomb-associated DNAm gain linked to proliferation-associated drift (Figure 5B, S3D). Notably, this gradual gain in DNAm appears to occur in a sufficiently coordinated manner across neighbouring CpGs to generate one or two dominant DNAm configurations along individual molecules. By contrast, DRs with three or more clusters were less strongly dominated by Polycomb-associated DNAm gain and showed a greater contribution from heterochromatin-associated DNAm loss (Figure 5A). In these cases, the coexistence of DNAm gain and loss across CpGs within the same region may therefore increase the number of possible molecule-level DNAm configurations, resulting in a larger number of distinct DNAm clusters recovered by epiDELO.

If this multi-cluster configurations observed in nnMCL reflect DNAm heterogeneity acquired during B-cell proliferative history and tumour evolution, the corresponding regions would be expected to show more homogeneous DNAm patterns in NBCs. To test this, we used epiDELO’s ability to analyse user-defined regions and deconvoluted NBC long-read data within the nnMCL-derived RVMs, using the same variable CpGs identified in the tumour sample. Consistent with our expectation, 94.5% of the regions were assigned to a single DNAm cluster in NBCs (Figure 5D). This suggests that much of the regional DNAm heterogeneity detected by epiDELO in nnMCL is absent from the corresponding loci in NBCs. In fact, fewer than 10% of the nnMCL-derived variable CpGs showed intermediate DNAm levels in NBCs (Figure S3E).

Together, these results show that epiDELO identifies regions shaped by biologically relevant processes operating in malignant cells, such as proliferation-associated drift. Importantly, the long-read analysis further reveals that these changes are not distributed randomly across individual DNA molecules, but instead show a structured organization along reads. Although proliferation-associated drift is generally considered a gradual and stochastic process, most deconvoluted regions were resolved into only one or two dominant DNAm clusters. This suggests that drift-related DNAm changes frequently occur in coordinated molecular configurations, consistent with the emergence of recurrent DNAm states across cells or cell populations. Such organization cannot be resolved from population-averaged DNAm measurements, which collapse these distinct configurations into intermediate DNAm levels. By jointly examining multiple CpGs along individual molecules, epiDELO therefore provides a view of proliferation-associated drift that is inaccessible to conventional bulk DNAm analyses.

### Haplotype analysis identifies imprinted regions and pre-clonal DNAm changes in nnMCL

Intrigued by the extent of molecular coordination observed across many DRs, we probed further into potential mechanisms behind it and investigated allele-specificity, focusing on the 1,272 DRs deconvoluted into two DNAm clusters. Heterozygous SNPs were used to assign each read in the nnMCL long-read data to one of two haplotypes. We then calculated the Adjusted Rand Index (ARI), which quantifies the agreement between read assignments to DNAm clusters and haplotypes (55). An ARI of 0 indicates random distribution of the two haplotypes across the DNAm clusters, whereas an ARI of 1 represents perfect correspondence between DNAm clusters and haplotypes; negative values indicate less agreement than expected by chance. We classified the DRs in which at least 80% of the reads could be assigned to a haplotype and with an ARI greater than 0.8 as allele-specific DRs (as-DRs). Overall, 528 DRs (41.5%) met these met these criteria in the nnMCL sample. To verify whether these criteria capture allele-specific DNAm, we compared the as-DRs with 72 ubiquitously imprinted regions where DNAm is uniformly high in one allele and low in the other (44). Seven as-DRs overlapped with these imprinted regions. Analysis of the bulk DNAm profiles of these seven regions across B-cell differentiation corresponded to the expected consistently intermediate DNAm levels (Figure 5E, left) However, most as-DRs did not overlap with the 72 known imprinted regions and instead showed gradual DNAm gain consistent with proliferation-associated drift, as described above (Figure 5E, right).

This broadly observed allele-specificity is partially unexpected, as proliferation-associated drift is a stochastic process that is not expected to preferentially affect a specific haplotype. A possible explanation for this could be that the observed allele-specificity may derive from DNAm changes acquired before tumour development or early after transformation that get subsequently propagated during clonal expansion. Indeed, fluctuating DNAm states can act as lineage markers, with the DNAm configuration present in a pre-clonal cell becoming highly represented among its descendants (15; 14). According to this model, DNAm patterns that were stochastic and variable across healthy MBCs become consistently associated with a specific haplotype following the selection and expansion of a single tumour-founding clone, resulting in a strong agreement between DNAm cluster and haplotype assignment.

We therefore returned to NBCs to determine whether corresponding DRs already displayed DNAm heterogeneity and, if so, whether these patterns were associated with a specific genetic haplotype before the extensive proliferative history of nnMCL. As expected, most regions collapsed into a single cluster, given that the DNAm profiles of the CpGs within the DRs in NBCs were mostly fully methylated or unmethyalted (Figure S3E). Although most regions collapsed into a single DNAm cluster, a subset of 91 DRs (5.4% of the total) retained two or more clusters, indicating that a subset of the DNAm heterogeneity observed in nnMCL is already present in low-proliferative NBCs. Of these 91 DRs, 85 had also been separated into two or more clusters in nnMCL. Despite this pre-existing heterogeneity, the corresponding DNAm configurations were substantially less associated with genetic haplotypes in NBCs than in nnMCL, as reflected by significantly lower ARI values (paired Wilcoxon test, p = 2.057 *·* 10^*−*07^; Figure 5F). In fact, only eight DRs (out of 85) showed strong allele-specificity in NBCs (ARI *≥* 0.8), seven of which overlapped known ubiquitously imprinted loci (44). Thus, outside of constitutively allele-specific regions such as imprinted loci, DNAm heterogeneity in NBCs was generally not consistently linked to a particular haplotype. In contrast, the strong haplotype association in nnMCL could therefore suggest a clonal propagation of a pre-existing or early-acquired DNAm configuration during tumour expansion, rather than constitutive allele-specific DNAm. This finding is consistent with previous studies demonstrating that the DNAm landscape of B-cell malignancies is strongly influenced by the epigenetic programmes of their healthy cellular counterparts, with many DNAm patterns reflecting physiological B-cell differentiation rather than tumour-specific alterations (42; 37).

This molecule-level resolution, enabled by epiDELO, provides a possible explanation for the intermediate DNAm levels observed in healthy tissues at bulk level, which may reflect mixtures of distinct DNAm configurations rather than randomly intermediate DNAm across molecules. Whether these patterns represent stable cellular subpopulations, transient states, or stochastic demethylation is unclear. Neither is it known whether their transition to a haplotype-associated configuration plays a role in nnMCL formation. Nevertheless, their detection provides a new perspective on potential role of pre-existing epigenetic heterogeneity in tumour evolution.

## Conclusion

Here, we developed epiDELO, a nextflow pipeline for resolving heterogeneous DNAm patterns from nanopore long-read sequencing data. By iterative clustering of long reads based on the similarity of their molecular DNAm patterns, epiDELO recovers recurrent DNAm signatures across individual DNA molecules without requiring the number or biological identity of the underlying populations to be specified in advance. This allows the same framework to disentangle heterogeneity arising between cell populations, epigenetic states or genetic haplotypes.

A key strength of epiDELO is that the DNAm features used for deconvolution can be defined according to the biological question. Regions of Variable Methylation can either be identified directly from the data, but predefined regions or CpGs can also be included or excluded when prior biological information is available. This flexibility makes it possible to focus the analysis on specific sources of DNAm variation while retaining an unsupervised reconstruction of the resulting molecular patterns.

Using an *in silico* mixture of breast cell lines, we showed that epiDELO can recover both cell-line-specific DNAm signatures as well as DNAm states shared across cellular populations, demonstrating that the method resolves the dominant structure of DNAm heterogeneity. Subsampling analyses further showed that these assignments are robust over a range of sequencing depths, although the reliable resolution of increasingly complex DNAm mixtures depends on sufficient coverage per cluster.

Application to a primary nnMCL sample further revealed that DNAm changes associated with proliferation-related drift are organized into recurrent molecule-level configurations that are obscured by population-averaged measurements. Integration with haplotype information additionally showed that some of these configurations become strongly allele-associated in the tumour, consistent with clonal propagation of pre-existing or early-acquired DNAm states. We further demonstrate the usefulness of *a priori* region specification by profiling the tumor-defined regions in a healthy precursor sample (NBC).

Together, these analyses establish epiDELO as a flexible approach for interrogating intra- and intercellular patterns that are otherwise obscured by population-averaged measurements. While the interpretation of such methylome deconvolution can be challenging, this further indicates the usefulness of cataloguing variability of DNAm genome-wide and identifying which environmental or developmental stimuli they correspond to, overall allowing to refine sets of variable CpG positions used for deconvolution tailored to specific biological questions of interest.

## Code availability

The epiDELO pipeline is available at https://github.com/jdenkena/epidelo and the code for the downstream analysis can be found at https://github.com/lalbinatio/epiDELOtools.

## Author contributions statement

Conceptualisation: MCT and JD, with input from RB, OW, HL and LA; Data generation: SK, JH, AR and RZQ; Data analysis: JD, LA and AG; Manuscript writing – first draft: JD, MCT, RB and LA; Manuscript writing – review and editing: all authors; Supervision: MCT, RB and JD; Funding acquisition: MCT, RB, HL, OW and LA.

## Acknowledgments

We especially thanks Omar Abou Saada for answering questions about the nPhase algorithm. We thank Prof. Martin Vingron and the Department of Computational Molecular Biology - especially including Dr. Hossein Moeinzadeh and Dr. Pay Giesselmann - for their scientific input. The authors thank the anonymous reviewers for their valuable suggestions.

