## Supplementary Figures 1-3 for "epiDELO resolves inter- and intra-cellular DNA methylation heterogeneity from nanopore long reads"

### Supplemetary Information

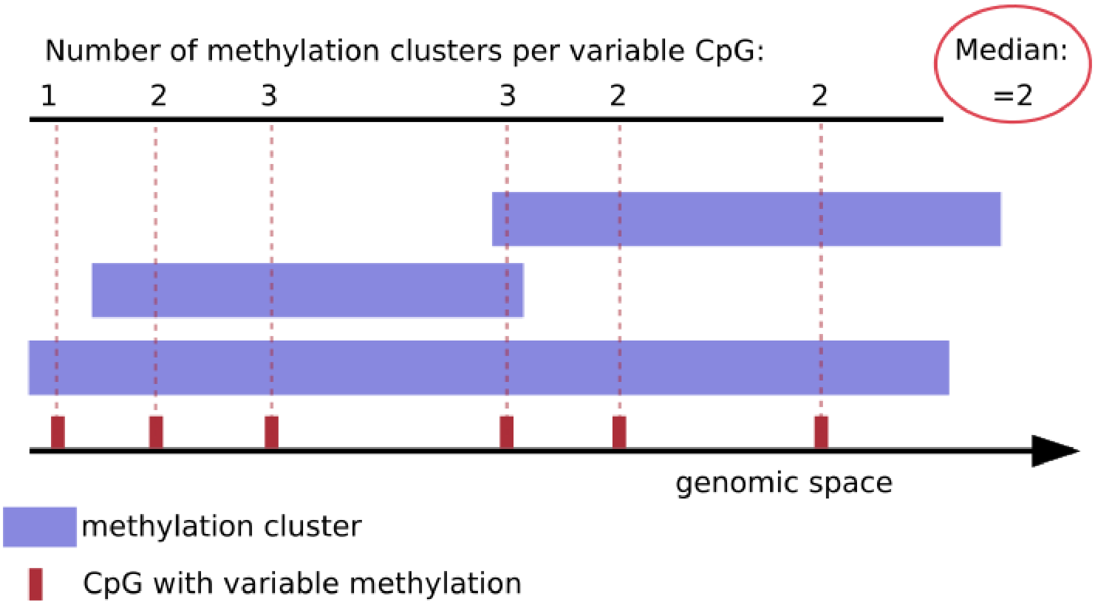


Figure S1: Schematic of how the number of methylation clusters per DR is calculated. It is defined as the median number of methylation clusters that cover each variable CpG. In this example the (median) number of methylation clusters per DR is 2.

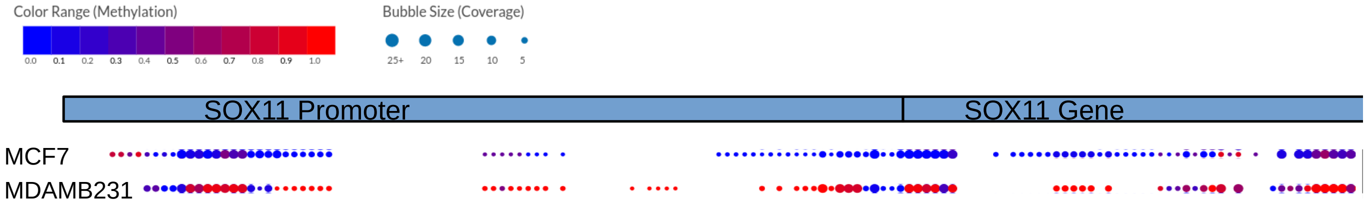


Figure S2: Methylation levels around SOX11 Promoter and Gene of breast cancer cell lines MCF-7 and MDA-MB-231, taken as a screenshot from depmap portal (https://depmap.org/portal/gene/SOX11?tab=characterization&characterization=cpg_methylation)

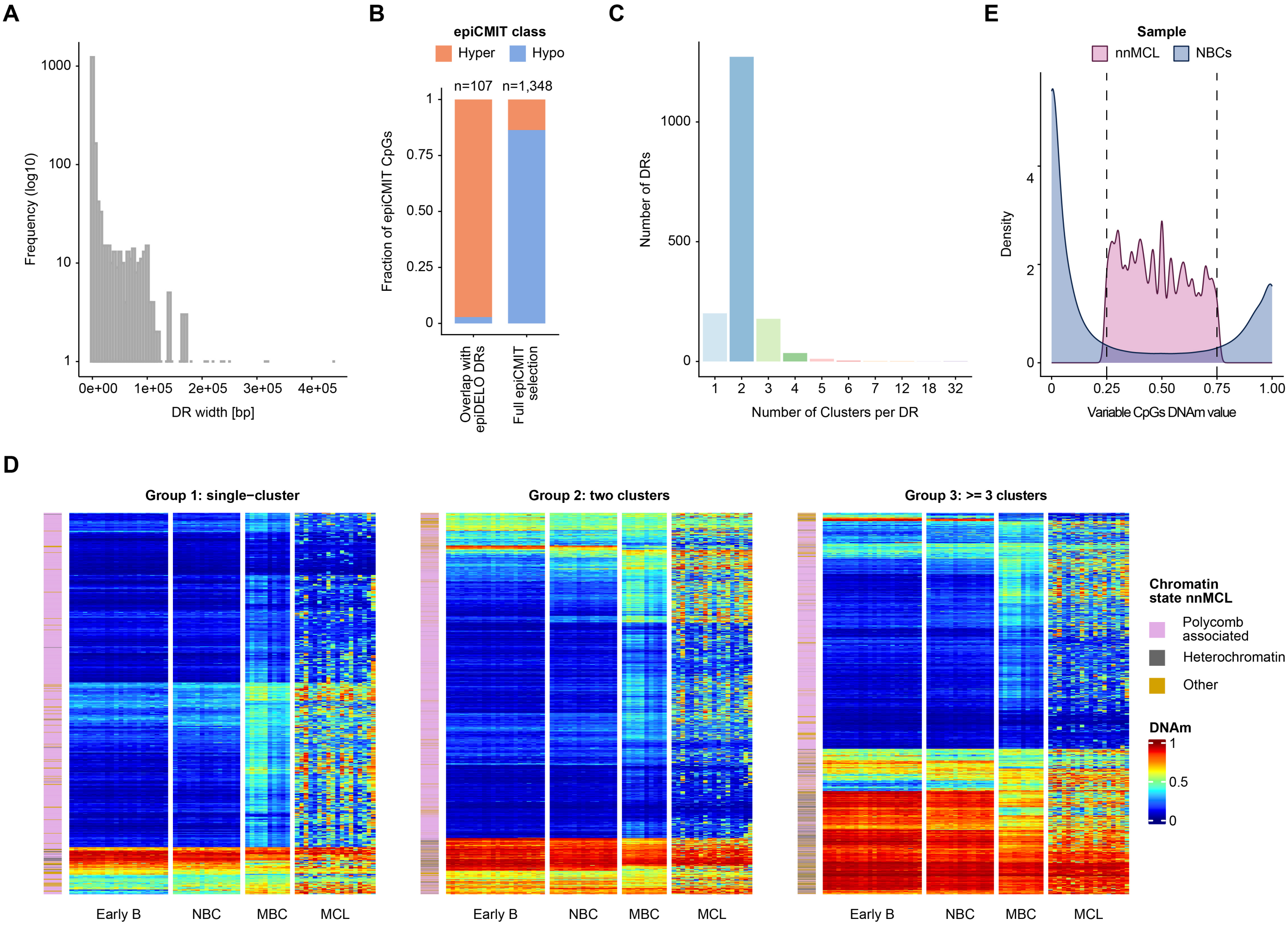


Figure S3: **(A)** Distribution of DR width. **(B)** Fraction of epiCMIT CpGs overlapping with epiDELO DRs compared to the full epiCMIT selection. **(C)** Distribution of number of DNAm clusters per DR. **(D)** Heatmaps of DNAm levels of CpGs intersection with DRs that were deconvoluted into 1, 2, or at least 3 DNAm clusters across B-cell differentiation. Color coded bar on the left side of the heatmaps indicated association to chromatin state in nnMCL reference sample. **(E)** Distribution of DNAm levels across CpGs located in nnMCL-derived RVMs in the nnMCL vs. the naive B-cell (NBC) sample.
